# A Suv420H2 Splice Variant regulates gene expression independent of methyltransferase activity

**DOI:** 10.64898/2026.12.21.775801

**Authors:** Mariya Hussain, Nicole Hermance, Amity L Manning

## Abstract

The KMT5C/Suv420H2 histone methyltransferase promotes trimethylation of lysine 20 on Histone H4, a repressive mark that is a hallmark of constitutive heterochromatin. Working alongside H3K9me3 and HP1, H4K20me3 promotes chromatin compaction and helps stabilize condensed chromatin structure that functions to silence repetitive DNA and transposable elements and has been implicated in lineage-specific gene silencing and cellular senescence. However, the extent to which Suv420H2 influences cellular pathways through its enzymatic activity or through protein-protein interactions remain unclear. Here, we describe an alternatively spliced KMT5C transcript that encodes for a Suv420H2 variant that retains its C terminal heterochromatin targeting module (HTM) but lacks methyltransferase activity. We demonstrate that overexpression of the canonical or alternatively spliced isoforms leads to similar gene expression changes, suggesting a methyltransferase-independent role for Suv420H2 in gene regulation.

## Background

Epigenetic regulation encompasses mechanisms that modulate gene activity and chromatin structure without altering the DNA sequence (Bird, 2007). Unlike changes to the genetic sequence itself, some epigenetic regulatory states can be maintained across cell divisions, allowing gene activity patterns in progeny cells (Hathaway et al., 2012). These processes include DNA methylation and various chemical modifications of histone proteins (Bird, 2007). Histone modifications arise when specific amino acid residues within histone proteins undergo post-translational chemical changes (Allfrey et al., 1964; Kuo et al., 1996). Many such modifications occur on the histone tails that project from the nucleosome, serving as sites for the attachment of diverse chemical groups (Kuo et al., 1996). The most common histone modifications are acetylation, methylation, phosphorylation, and ubiquitination (Allfrey et al., 1964; Hendzel et al., 1997; Sun & Allis, 2002). These modifications are distributed non-uniformly across the genome (Mikkelsen et al., 2007). Histone modifications influence chromatin organization by altering interactions within and between nucleosomes (Dorigo et al., 2003; Mikkelsen et al., 2007). Histone tails interact with adjacent nucleosomes, thereby contributing to chromatin folding and packing (Dorigo et al., 2003). Chemical modifications at specific amino acid residues can modulate these interactions and affect nucleosome association (Shogren-Knaak et al., 2006). In addition, histone modifications can influence chromatin by mechanisms other than direct changes in physical packing (Bannister et al., 2001).

Suv420H2, a methyltransferase enzyme encoded by the KMT5C gene, is recruited to chromatin in an HP1 -dependent manner whereby HP1 interacts with both H3K9me3 (placed by Suv39 enzymes) and the C-terminal heterochromatin targeting module of Suv420H2 (Schotta et al., 2004; Souza et al., 2009). Suv420H2 localization at repetitive elements is further enriched by interactions with the retinoblastoma family of proteins (Gonzalo et al., 2005). Once localized to chromatin, Suv420H2 tri-methylates pools of mono-methylated H4K20 substrate, promoting further compaction and transcriptional repression (Grewal & Moazed, 2003). Suv420H2/H4K20me3 plays an important role not only in the maintenance of constitutive heterochromatin (Benetti et al., 2007; Schotta et al., 2004; Schotta et al., 2008), but also in lineage specific gene silencing (Kurup et al., 2020) and the broader gene silencing that accompanies cellular quiescence and senescence (Bierhoff et al., 2014; Evertts et al., 2013; Nelson et al., 2016). In cancer contexts where H4K20me3 levels are low (Fraga et al., 2005), corresponding de-repression of satellite repeats and the transposable elements that are often embedded within them, contribute to genomic instability (Saksouk et al., 2015).

Other work has suggested that Suv420H2 may also influence cellular functions independent of its methyltransferase activity. For example, the Schotta group demonstrated that expression of a Suv420H2 construct that lacks the methyltransferase-conferring SET domain localizes to heterochromatin and rescues mitotic defects that result from the deletion of KMT5B/Suv420H1 and KMT5C/Suv420H2 genes (Hahn et al., 2013; Schotta et al., 2004). In another study, Suv420H2 interaction with the transcriptional coactivator PGC-1a in primary mouse hepatocytes was shown to limit degradation of PGC-1a, thereby promoting gluconeogenic gene expression. This Suv420-dependent regulation of glucose production was sustained by catalytically inactive KMT5C mutants, confirming this regulation occurs independent of Suv420H2’s methyltransferase activity (Zhao et al., 2025). Here, we describe a broadly expressed but previously uncharacterized splice variant of Suv420H2 that lacks methyltransferase activity yet sustains gene regulatory function.

## Results

### A protein-encoding KMT5C splice variant with a truncated SET domain is expressed across a range of tissue types

The Human Protein Atlas/Uniprot describes that the KMT5C gene encodes for two protein-encoding splice variants. The canonical isoform produces a mature mRNA of 2,786 bp that contains 9 exons (KMT5C-201: ENST00000255613.8) and encodes for a 462 amino acid protein that functions as a histone methyltransferase to promote di and tri methylation of H4K20 and has critical roles in heterochromatin formation, genome stability, and DNA repair (Hahn et al., 2013; Souza et al., 2009). An alternatively spliced isoform (KMT5C-212; ENST00000630497.1) creates a 7 exon transcript that utilizes an alternative start codon and encodes for a 347amino acid protein product that lacks the first 115 amino acids, including 12 amino acids of the methyltransferase activity-conferring SET domain (Figure 1A). Exon expression data from (The Genotype-Tissue Expression (GTEx) Project) Analysis Release V10 indicates that KMT5C-212 is expressed across tissue types at levels comparable to that of the canonical KMT5C-201 transcript.

**Figure 1:**
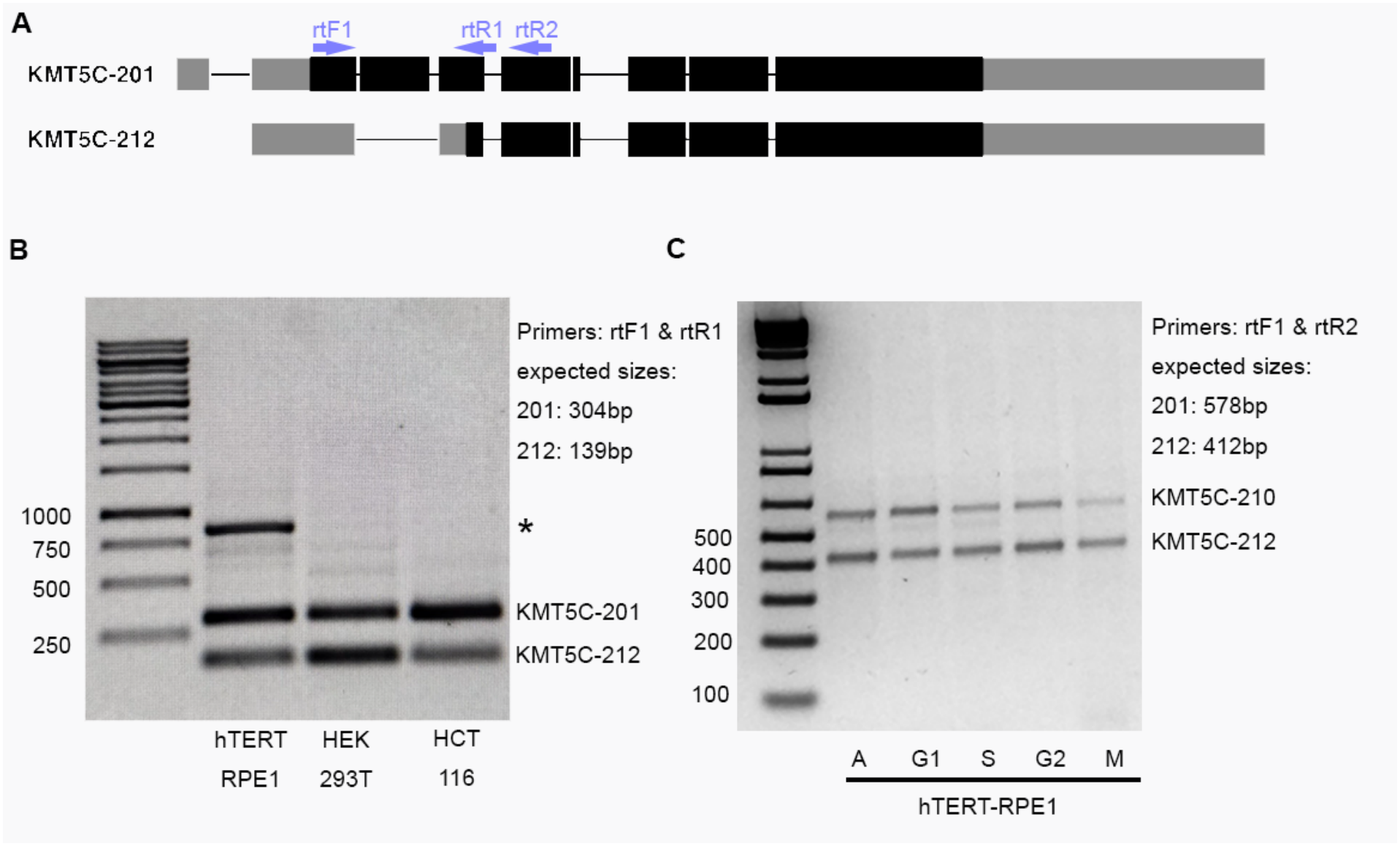
An alternatively spliced KMT5C is detected across cell lines and throughout the cell cycle. A) alternative splicing of the KMT5C gene results in an isoform that lacks all of exon 3 and part of exon 4, utilizes an alternative start codon, and is predicted to encode for a protein that lacks the first 115 amino acids found in the canonical full-length isoform. B) Consistent with exon expression data from the GTEx showing expression of the KMT5C-212 variant across tissue types, PCR analysis of RNA isolated from cultured cell lines reveal comparable levels of KMT5C-201 and KMT5C-212 and C) across cell cycle stages of drug-synchronized hTERT-RPE-1 cells. A: asynchronously proliferating, G1: arrested with CDK2 inhibitor palbociclib, S: arrested with replication inhibitor aphidicolin, G2: arrested with CDK1 inhibitor R03306, M: arrested with microtubule poison nocodazole. * Indicates a non-specific PCR product

To determine if the canonical and splice variants of KMT5C are also expressed in cultured cell lines, we performed PCR -based amplification of purified RNA from hTERT-RPE-1 (Retinal pigment epithelial), HEK 293T (embryonic kidney), and HCT116 (colon cancer) cells with primers that amplify across exons 2 through 5 (a region that includes the sequence missing from the splice variant). Consistent with the expected amplicons from full length (KMT5C 201) and splice variant (KMT5C 212) transcripts, respectively, we detected two bands at 304bp and 139bp (Figure 1B). The similar abundance of the bands suggests that the alternatively spliced transcript is expressed at levels comparable to those of the canonical transcript. Similar analysis of transcript abundance in hTERT-RPE-1 cells synchronized in G1 (Palbociclib, inhibition of CDK2/4 inhibitor), S (aphidicolin, inhibition of DNA polymerases), G2 (R03306, inhibition of CDK1), and M (nocodazole, microtubule poison) indicate that both transcripts are stable and/or expressed similarly throughout the cell cycle (Figure 1C).

### The Suv420H2^SV212^ splice variant retains capacity for chromatin association but exhibits reduced heterochromatin targeting during mitosis

Commercially available Suv420H2 antibodies can recognize exogenously expressed Suv420H2 by western blot analysis but also detect a non-specific band that migrates at ∼50kDa, the expected size of Suv420H2, that is not lost upon genetic deletion of the KMT5C gene (Supplemental Figure 1). Therefore, to bypass this technical limitation and validate that the splice variant transcript encodes for a stable protein, we engineered hTERT-RPE-1 cells to carry inducible expression constructs of GFP-tagged or Halo-tagged canonical, full length Suv420H2 (Suv420H2^FL201^) or the Suv420H2 splice variant (Suv420H2^SV212^) (Figure 2A & 2B). Following induced expression of each GFP-tagged Suv420H2 construct, cells were fixed, extracted to remove soluble protein, and stained with GFP -specific antibodies and DAPI to stain chromatin. Immunofluorescence imaging was performed to assess Suv420H2 protein localization. In interphase cells Suv420H2^FL201^ -GFP localizes to DAPI-stained nuclei with both a diffuse chromatin co-localization and formation of discrete foci that often cluster around DAPI-poor nucleoli, a staining pattern that has been previously described for Suv420H2 and that is consistent with heterochromatin localization (Schotta et al., 2004; Souza et al., 2009). Similarly, Suv420H2^SV212^ -GFP, which retains the HP1-interacting heterochromatin targeting module (HTM) within the C terminus, retains both a diffuse chromatin localization and speckled foci staining patterns (Figure 2C).

**Figure 2:**
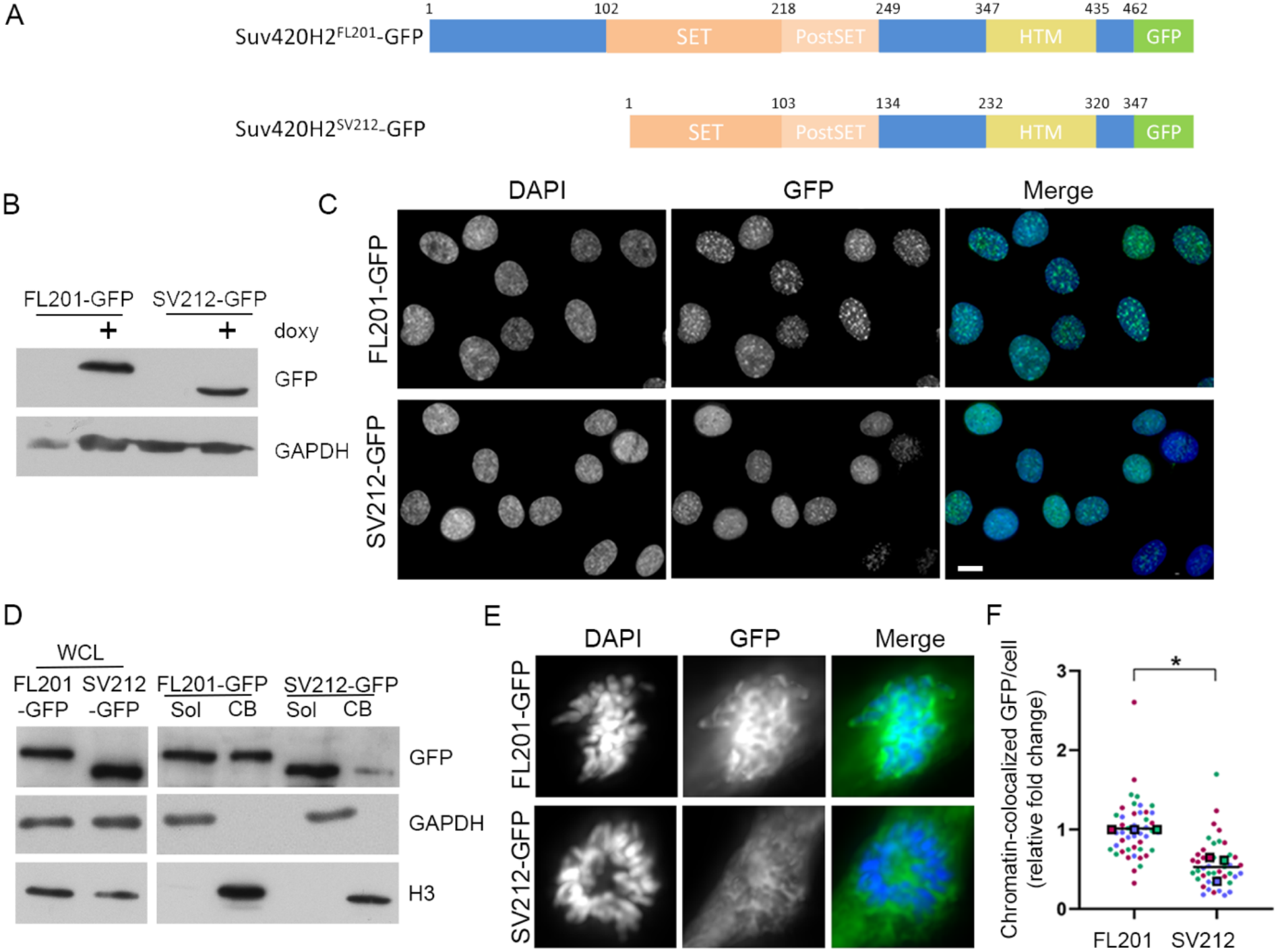
KMT5C/Suv420H2^SV212^ retains chromatin association and forms heterochromatin foci in interphase but not mitotic cells. A) hTERT-RPE-1 cells were engineered to overexpress GFP-tagged Suv420H2^FL201^ or Suv420H2^SV212^ under the control of an inducible promoter. B & C) Western blot analysis and representative images of cells fixed, extracted to remove soluble protein, and stained for GFP and DAPI indicate both variants are expressed, trafficked to the nucleus, and capable of forming punctate typical of heterochromatin-localized proteins. D & E) Representative images and quantification of Suv420H2-GFP co-localized with DAPI-stained chromatin in mitotic cells, together with F) cell fractionation to separate chromatin bound and soluble proteins from mitotic cells indicate Suv420H2^FL201^ but not Suv420H2^SV212^ remains stably associated with mitotic chromatin. Quantitative immunofluorescence measurements were made on a minimum of 30 cells per condition for each of 3 independent biological replicates (color-coded). A students paired t-test compares averages across replicates, *: p< 0.05.

In addition to punctate nuclear staining in interphase, Suv420H2 has previously been shown to be enriched at pericentromeric and telomeric heterochromatin during mitosis (Benetti et al., 2007; Hahn et al., 2013; Schotta et al., 2004). In accordance with this, cell fractionation experiments indicate that Suv420H2^FL201^ distributes comparably between chromatin bound and soluble pools isolated from mitotic-synchronized cells. In contrast, Suv420H2^SV212^ remains soluble and is not competent to fractionate with mitotic chromatin (Figure 2D). These data are supported by post-extraction immunofluorescence imaging of prometaphase cells demonstrating co-localization of DAPI stained chromatin with Suv420H2^FL201^ but not Suv420H2^SV212^ (Figure 2E & 2F).

### The Suv420H2^SV212^ splice variant lacks HMT activity and fails to promote chromatin compaction

The full length Suv420H2 (Suv420H2^FL201^) has a central SET domain (aa102-218), that is required for methyltransferase activity, with flanking pre (aa1-101) and post SET (aa219-249) domains that serve as structural anchors and confer substrate specificity (Nakao et al., 2024; Shi et al., 2022)(Figure 2A). While the C terminal domain of Suv420H2 is predicted to be relatively unstructured and yield low confidence predictions, the AlphaFold-generated structure of the N terminus, together with the core SET domain of the Suv420H2 protein (aa1-218) has a high confidence and accurately recapitulates the experimentally defined crystal structure (Wu et al., 2013). The protein product of the KMT5C 212 splice variant (Suv420H2^SV212^) preserves the full C terminal domain but lacks the pre-SET domain and the first 12 amino acids of the SET domain. To understand how this truncation may impact protein structure, we compared the predicted 3D models of domain architecture using AlphaFold/ColabFold to model the SET-domain sequences in each isoform. This analysis indicated that, although the splice variant lacks the first 12 amino acids of the SET domain, it retains high structural similarity to the canonical SET domain, with a Cα root-mean square deviation (RMSD) of 1.87A across the 103 shared amino acids (Figure 3B).

**Figure 3:**
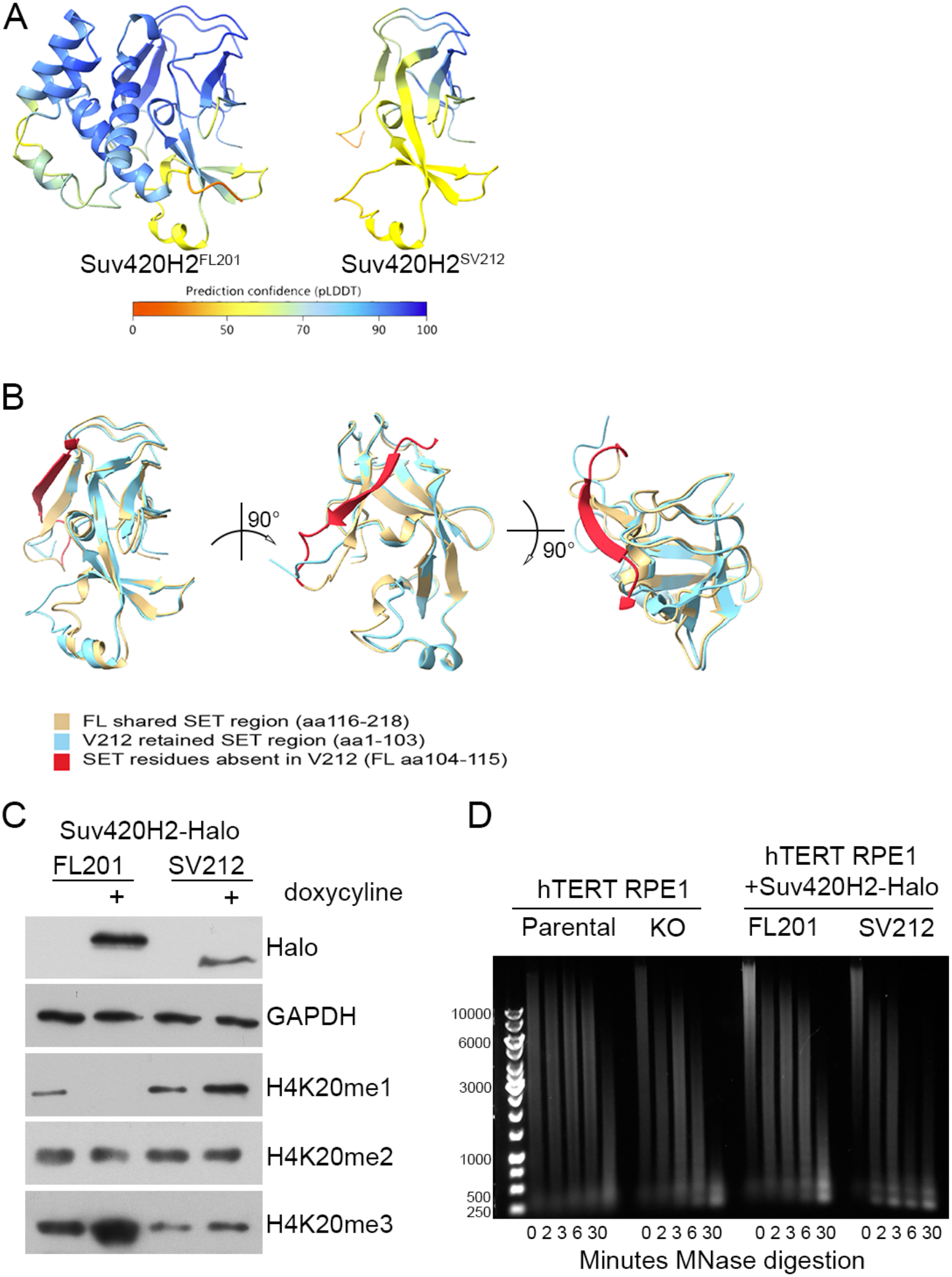
Suv420H2^SV212^ lacks methyltransferase activity. A) alpha fold structure of Suv420H2^FL201^ where color scale indicated predictive confidence. B) 3 rotated views of the ColabFold generated overlay of SET domains from Suv420H2^FL210^ (gold: residues in common with, red: 12 residues absent from SV212) and Suv420H2^SV212^ (cyan). C) Western blot analysis of Histone H4 methylation following induced overexpression of Suv420H2^FL210^ or Suv420H2^SV212^ shows an increase in trimethylation following expression of the Suv420H2 full length protein but not the splice variant. D) Micrococcal nuclease digested fragments from Suv420H2^KO^, Suv420H2^FL201^ overexpressing, Suv420H2^SV212^ overexpressing, or hTERT-RPE1 parental cells visualized by agarose gel electrophoresis indicates the full length Suv420H2 protein but not the splice variant limits time-dependent generation of mono- and di-nucleosome populations (indicated by bands ∼150bp and 300bp, respectively). Images are representative of three independent biological replicates.

Suv420H2 promotes tri methylation of H4K20, which in turn promotes chromatin compaction (Southall et al., 2014). To understand how the truncated SET domain in the splice variant impacts methyltransferase activity, we induced expression of each Suv420H2 Halo-tagged construct, prepared cells lysates and performed western blot analysis of H4K20me1, me2, and me3 levels. While induced expression of the Suv420H2^FL201^-Halo led to an increase in H4K20me3 and a corresponding decrease in H4K20me1, cells expressing Suv420H2S^V212^ - Halo retained levels of H4K20me1 and me3 comparable to that of control cells that did not overexpress Suv420H2, indicating that loss of the preSET and the first 12 amino acids of the SET domain is sufficient to compromise methyltransferase activity (Figure 3C). Consistent with the methyltransferase activity conferred by the FL protein and lacking from the splice variant, Suv420H2^FL201^-Halo, but not Suv420H2^SV212^ -Halo, was able to drive chromatin compaction and subsequently confer resistance to micrococcal nuclease digestion (Figure 3D).

### Suv420H2 drives gene expression changes independent of methyltransferase activity

H4K20me3 is a key epigenetic mark that drives chromatin compaction (Lu et al., 2008), transcriptional repression (Bierhoff et al., 2014), and constitutive (Hahn et al., 2013; Schotta et al., 2004) or facultative heterochromatin formation (Chadwick & Willard, 2004). Suv420H2-dependent methyltransferase activity has been implicated in the regulation of gene expression (Bierhoff et al., 2014; Viotti et al., 2018) and cell differentiation (Kurup et al., 2020; Nicetto et al., 2013). Given that Suv420H2^SV212^ remains competent to bind chromatin but insufficient to localize to heterochromatin or promote H4K20me3, we next examined how the transcriptome changes with Suv420H2 overexpression and whether gene expression changes are dependent on methyltransferase activity or sufficient to be induced by Suv420H2^SV212^. To understand the methyltransferase-dependent changes in gene expression, we performed RNAseq analysis on parental hTERT-RPE-1 cells, those overexpressing Suv420H2^FL201^-GFP, and those overexpressing Suv420H2^SV212^-GFP. These analyses revealed 562 genes that were consistently misregulated (>2-fold change, FDR<0.05) across three biological replicates, including 398 genes that were downregulated following the overexpression of Suv420H2^FL201^ (Figure 4A). Interestingly, although Suv420H2^SV212^ shows no detectable methyltransferase activity and is insufficient to drive micrococcal nuclease-resistant chromatin compaction, our analysis implicates overexpression of Suv420H2^SV212^ in the downregulation of 307 genes (Figure 4A).

**Figure 4:**
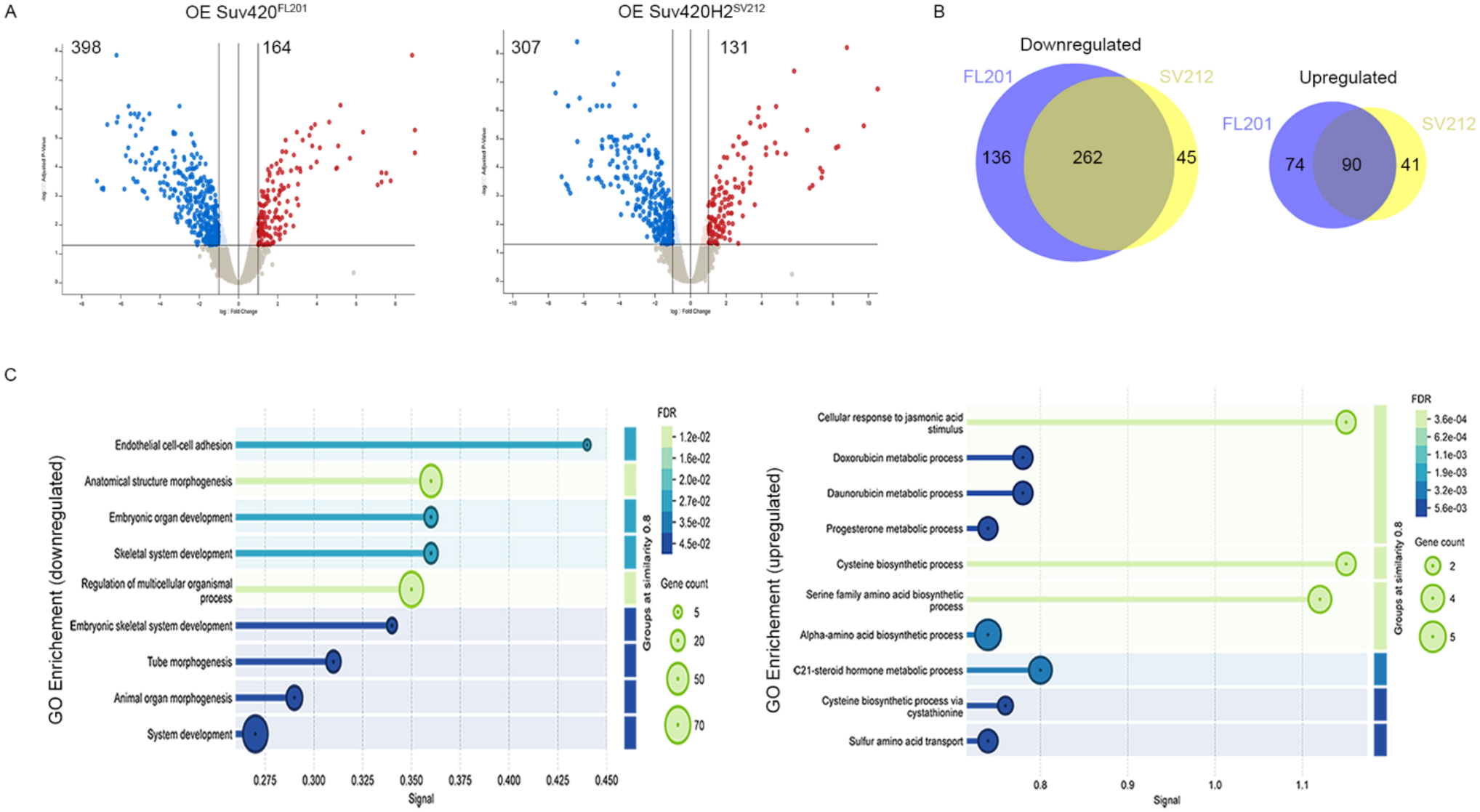
Expression of either Suv420H2^FL201^ or Suv420H2S^V212^ induce similar transcriptional changes. A) Volcano plots representing all transcripts identified by RNA sequencing. Transcripts that have a 2-fold or greater change in expression and adjusted false discover rate (FDR) < 0.05 following 24h expression of either the full length or splice variant Suv420H2 protein relative to hTERT-RPE-1 cells are shown in blue (downregulated) and red (upregulated). B) Ven diagrams and C) enriched gene ontology terms representing the 262 downregulated (left) and 90 upregulated (right) genes that were found to be similarly altered by expression of both Suv420H2 constructs. RNA sequencing was performed on three independent replicates of each cell line under asynchronously proliferating conditions.

Of the 164 genes upregulated following Suv420H2^FL201^ overexpression, ∼55% (90/164) were similarly upregulated when Suv420H2^SV212^ was overexpressed (90/131) (Figure 4B). These co-regulated genes were enriched for metabolic processes (Figure 4C). Similarly, of the 398 genes downregulated in Suv420H2^FL201^ overexpressing samples, 262 (∼66%) were similarly repressed following overexpression of Suv420H2^SV212^ (262/307) (Figure 4B). GO term analysis revealed this group of transcripts was enriched for genes involved in developmental and embryonic processes (Figure 4C). Quantitative PCR-based analysis of eleven of the most highly upregulated and downregulated genes across all samples (Figure 5A) was validated in cells expressing Suv420H2^FL201^-Halo and Suv420H2^Sv212^-Halo (Figure 5B).

**Figure 5:**
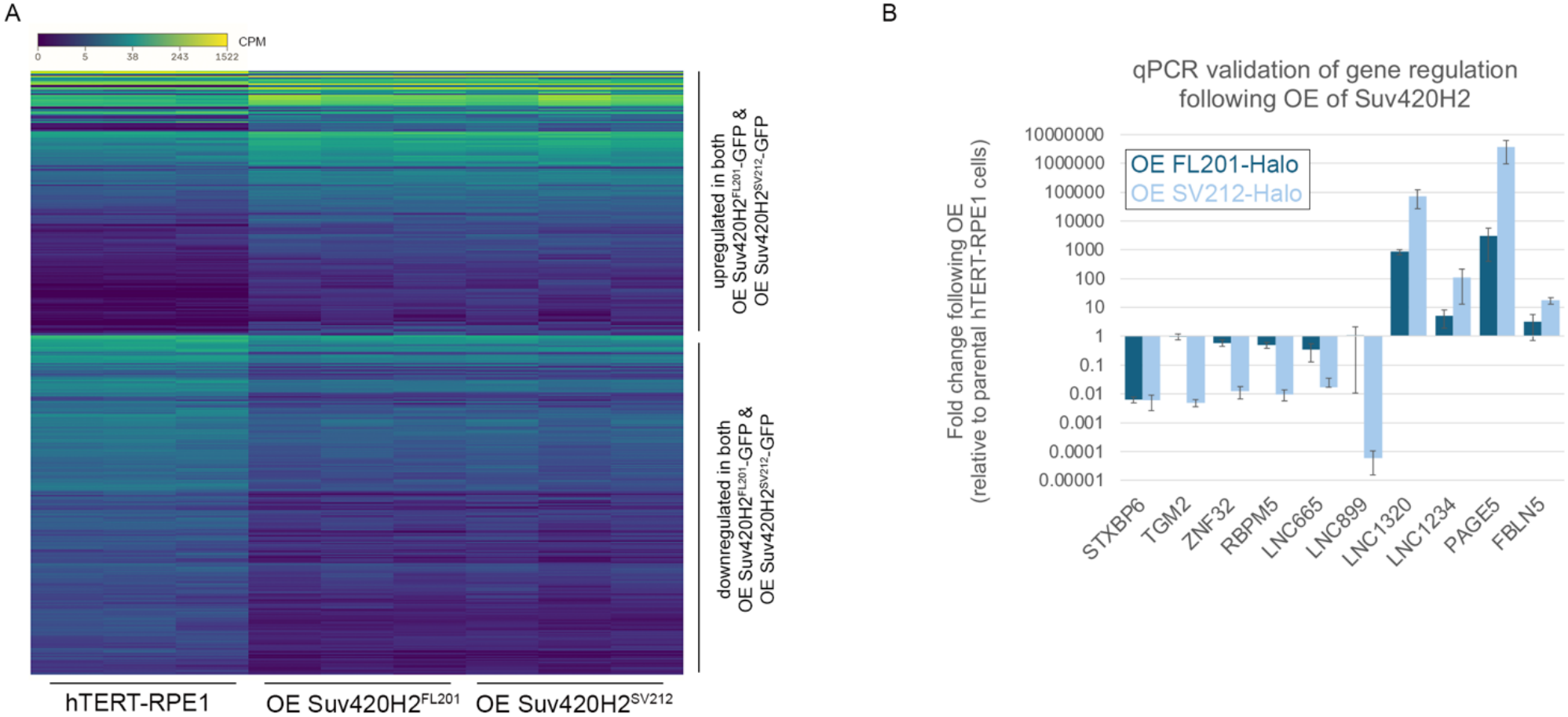
qPCR validation of methyltransferase-independent gene regulation by Suv420H2^SV212^. A) Heatmap depicting the 434 genes significantly upregulated or downregulated at least 2-fold following 24h overexpression of either Suv420H2^FL201^-GFP or Suv420H2^SV212^-GFP. B) Transcript levels of highly misregulated genes identified by RNA sequencing of cells expressing the GFP-tagged Suv420H2 proteins were validated using qPCR analysis of independently generated cells expressing Halo-tagged Suv420H2^FL201^ or Halo-tagged Suv420H2^SV212^. qPCR analysis was performed on three independent replicates, with CT values for each transcript normalized to GAPDH for the given cell line and represented as average fold change relative to the parental hTERT-RPE-1 cells. Error bars resent standard deviation from the mean of three biological replicates.

## Discussion

Research has mainly characterized the structural and chromatin-associated properties of Suv420H2 in the context of the full-length protein. However, alternative RNA processing can produce distinct protein isoforms from the same gene, resulting in variation in amino acid sequences (Wang et al., 2008). One such mechanism is alternative splicing, in which different exons or splice sites are selected during precursor mRNA processing, leading to transcripts with distinct exon compositions (Pan et al., 2008; Wang et al., 2008). Here we show that the KMT5C gene encodes for two protein-encoding transcripts: the canonical Suv420H2 protein that has methyltransferase activity (FL201), and a splice variant that uses an alternative start codon and results in a protein that lacks the N terminus and first 12 aa of the SET domain (SV212). We demonstrate that while Suv420H2^SV212^ lacks the ability to drive trimethylation of H4K20 and does not promote chromatin compaction and nuclease resistance, it retains an ability to repress gene expression.

### Methyltransferase independent regulation of gene expression

Suv420H1 and Suv420H2-dependent methyltransferase activity have important functions in the regulation of repeat-rich and structural chromatin regions such as pericentric (Hahn et al., 2013; Schotta et al., 2004) and telomeric repeats (Benetti et al., 2007), rDNA (Bierhoff et al., 2014; Huang et al., 2021), and endogenous retrovirus and other transposon sequences (Kurup et al., 2020). By keeping these regions compact, Suv420H1/H2 prevents inappropriate transcription of repeat-derived RNAs and helps maintain genome stability (Hahn et al., 2013). Suv420H2 has also been implicated in promoter silencing more broadly, playing an important role in cell fate decision (Kurup et al., 2020; Nicetto et al., 2013) and reinforcing cellular senescence (Nelson et al., 2016). While these functions in transcriptional repression have been largely linked to the function of Suv420H2 as a methyltransferase, other studies suggest that Suv420H2 contributes to chromatin organization and gene regulation through mechanisms beyond its catalytic activity (Hahn et al., 2013), possibly involving interactions between the C terminal domain of Suv420H2 and HP1 proteins (Nakao et al., 2024; Schotta et al., 2004; Souza et al., 2009). Our work supports these findings, demonstrating that a naturally occurring splice variant lacking methyltransferase activity exhibits comparable gene regulatory function as the full-length isoform.

### Alternative splicing as a mechanism to modulate gene expression

Suv420H2 sits at the interface between chromatin state and cell fate (Kurup et al., 2020), such that its dysregulation can reprogram transcriptional (Viotti et al., 2018), replicative (Beck et al., 2012; Brustel et al., 2017), and DNA repair programs (Schotta et al., 2008) in ways that drive human disease, including tumorigenesis (Boonsanay et al., 2023; Nelson et al., 2016). Altered expression, localization, or post-translational control of Suv420H2 can therefore shift the balance between heterochromatin maintenance and aberrant gene activation, contributing to the genomic instability and transcriptional plasticity characteristic of cancer (Boonsanay et al., 2023; Hahn et al., 2013; Viotti et al., 2018). We propose that expression of an alternatively spliced Suv420H2 protein may serve as a regulatory step to impact these cellular processes by at least two independent mechanisms: first, by competing with the full-length protein for chromatin binding, the Suv420H2^SV212^ splice variant may preclude or alter the H4K20me3 pattern that would otherwise be orchestrated by Suv420H2^FL201^. This model is consistent with the conservation of the HP1-interacting domain within the retained C terminus and our observation that Suv420H2^SV212^ maintains nuclear localization and a speckled chromatin binding pattern consistent with that seen for heterochromatin. A second model poses that the N terminal 112 amino acids which are present in the full-length protein but missing in the splice variant of Suv420H2 may serve to regulate Suv420H2’s binding to and/or stability on chromatin, perhaps in response to post translational modifications. This model is consistent with our observations that while both isoforms bind chromatin comparably in interphase, Suv420H2^FL201^ but not Suv420H2^SV212^ retains chromatin association in mitosis. Importantly, these two models are not mutually exclusive and post translational modification may serve as an additional layer of regulation to differentially impact Suv420H2^FL201^ binding stability and shift the balance of Suv420^FL201^/ Suv420H2^SV212^ on chromatin.

Alternative splicing has been shown to influence the chromatin-associated properties of the functionally related Suv420H1 protein (Tsang et al., 2010). Tsang et al. (2010) identified a shorter Suv420H1 isoform generated by intron retention, which retains the catalytic SET domain but lacks a significant portion of the C-terminal region. In mouse fibroblast cells, the shorter isoform exhibited a more widespread cellular distribution, whereas the longer isoform accumulated primarily at pericentromeric heterochromatin. These isoform-specific distributions were mirrored in H4K20me3 patterns: the shorter isoform induced a widespread nuclear increase in H4K20me3, while the longer isoform promoted its enrichment at pericentromeric regions (Tsang et al., 2010). Here, we demonstrate that Suv420H2 is similarly subject to function-impacting alternative splicing. We show that, in this scenario, alternative splicing corrupts the methyltransferase activity, without abrogating chromatin association during interphase or Suv420H2’s capacity to suppress gene expression. Consistent with our observation that transcriptional repression driven by Suv420H2^FL201^ is largely conserved following overexpression of the catalytically inactive Suv420H2^SV212^, the retained C terminal domain is known to drive interactions with protein binding partners (like HP1) that in turn drive transcriptional repression. Together, these findings provide a mechanism by which Suv420H2 may regulate gene expression independent of H4K20me3 while highlighting the flexibility in protein regulation gained through alternative splicing of epigenetic regulators.

### Implications for modulating Suv420H2 function in disease

Mapping the upstream signals that govern Suv420H2 isoform levels and activity is important for explaining why its role appears context dependent, acting as a tumor suppressor in some malignancies (Boonsanay et al., 2023; Nelson et al., 2016) and as a facilitator of tumor progression in others (Viotti et al., 2018; Zeng et al., 2024). A critical and often overlooked question is which of Suv420H2’s functions depend on its catalytic SET domain, and which operate independently of methyltransferase activity, for example through scaffolding, protein-protein interactions, recruitment of chromatin-associated complexes, or non-histone substrate engagement. Distinguishing these modes has direct therapeutic implications. If a pro-tumorigenic function relies on catalytic activity, small-molecule inhibitors targeting the SET domain could be effective, but if it is driven by non-catalytic scaffolding, such inhibitors may leave the oncogenic function intact, explaining potential resistance or lack of efficacy.

Conversely, catalytic-independent functions may point toward alternative strategies, such as targeted protein degradation (e.g., PROTACs) or disruption of specific protein interfaces, which would eliminate the entire protein rather than only its enzymatic output. Separating these functions will also be important in order to anticipate off-target or toxic effects, since inhibiting a catalytic activity that supports normal genome maintenance could be detrimental in healthy tissue, while selectively targeting a tumor-specific non-catalytic interaction could offer a wider therapeutic window. Ultimately, resolving the methyltransferase-dependent and -independent roles of Suv420H2 will allow for more rational, mechanism-based therapeutic design and better patient stratification in diseases where this epigenetic modulator is dysregulated.

## Methods

### Cell Culture

hTERT immortalized RPE-1 (hereafter referred to as RPE-1), HEK 293T and HCT116 cells were grown in DMEM (Gibco) supplemented with 10% FBS (Sigma-Aldrich) and 1% penicillin/streptomycin (Gibco) and maintained at 37°C and 5% CO_2_. All cell lines were obtained from American Type Culture Collection (ATCC). High resolution immunofluorescence imaging with DNA stain (DAPI, Thermo Fisher Scientific) was used to monitor and confirm cell lines were free of *Mycoplasma* contamination. Expression of GFP-tagged or Halo-tagged Suv420H2 fusion proteins, was achieved by cloning the respective cDNA into pLenti CMV/TO Puro DEST (670-1) (Addgene plasmid #17293) (Campeau et al., 2009) along with a GFP or Halo entry vector using Gateway cloning. RPE-1 cells were infected with lentiviruses using Lipofectamine 3000 transfection reagent, according to the manufacturer’s instructions. Over expression of Halo- or GFP-tagged Suv420H2^FL201^ or Suv420H2^SV212^ was achieved by treatment with 2 µg/ml doxycycline for 16 h. Western blot analysis was used to confirm population-level expression of each construct.

### RNA isolation, cDNA synthesis and PCR

Suv420H2 transcript expression was analyzed in asynchronous cell populations by collecting RPE-1, HEK 293T, and HCT116 cells. For cell cycle-specific Suv420H2 transcript analysis, RPE-1 cells were treated for 20 hours with 1 μM palbociclib to induce G1 arrest, 2 mM aphidicolin for S-phase arrest, 8 μM RO-3306 for G2 arrest, or 100 ng/ml nocodazole for mitotic arrest prior to RNA isolation using TRIzol Reagent (IB47602; IBI Scientific). cDNA was synthesized from 2 μg of total RNA using random hexamer primers. PCR amplification was performed using DreamTaq DNA polymerase (EP0703; Thermofischer Scientific). The primer sequences can be found in Supplemental Table 1. PCR products were separated on a 2.5% agarose gel and visualized using an Azure 600 gel imager. Alternatively, RNA transcripts were quantitated by qPCR per the double delta Ct method that considers transcript changes relative to an internal control that is insensitive to the experimental manipulations (in this case *GAPDH* transcript), using transcript-specific primers (Supplemental Table 1), ABI 7500, and PowerUp SYBR Green Master Mix (Applied Biosciences).

### Immunofluorescence imaging

RPE-1 cells expressing Suv420H2^FL201^-GFP or Suv420H2^SV212^-GFP were seeded onto glass coverslips and treated with 2 μg/ml doxycycline for 20 hours. Untreated cells served as uninduced controls. Cells were fixed with 4% paraformaldehyde for 20 minutes at room temperature, washed with 1× PBS, permeabilized with 0.2% Triton X-100 for 10 minutes, and blocked with TBS-BSA for 30 minutes at room temperature. Coverslips were incubated with anti-centromere antibody (ACA) (1:500;15-243; Antibodies Inc) and anti-GFP-FITC antibody (Abcam,1:1000) in TBS-BSA overnight at 4°C. The following day, coverslips were washed with TBS-BSA and incubated with an anti-human far-red secondary antibody (1:1000) for 1 hour at room temperature. Coverslips were washed with TBS-BSA and incubated with α-tubulin antibody (1:1000) for 2 hours at room temperature, washed and incubated with an anti-mouse red secondary antibody (1:1000) in TBS-BSA containing DAPI for 1 hour at room temperature.

Coverslips were washed with TBS-BSA, mounted onto glass slides using antifade mounting medium (Prolong Gold Antifade, Invitrogen), and left overnight before imaging. Images were acquired using a Zyla sCMOS camera mounted on a Nikon Ti-E microscope equipped with a 60× Apo oil immersion objective. Exposure times for each fluorescence channel were maintained consistently across cell lines and experimental conditions. Images were analyzed using NIS-Elements.

To assess interphase nuclear localization, nuclei were classified based on the presence or absence of distinct GFP-positive speckles. Nuclear GFP fluorescence was quantified using DAPI-defined regions of interest (ROIs). For this analysis, sum GFP fluorescence intensity (SUM GFP) was measured within each ROI and normalized to the mean SUM GFP of FL-expressing cells from the corresponding biological replicate. Normalized measurements are presented as super plot displaying individual cell measurements and biological replicate means. Statistical comparisons were performed using a two-tailed paired Student’s t-test on the biological replicate means (n = 3).

### Western Blot

Cell extracts were prepared using 2× Laemmli sample buffer (1610737; Bio-Rad) supplemented with β-mercaptoethanol (M6250; Sigma-Aldrich). Samples were normalized to total cell number, and separated on an SDS-PAGE gel. Proteins were transferred to nitrocellulose membrane (88018; Thermofischer Scientific) and blocked with 5% nonfat milk in 1× TBST or 5% BSA in 1x TBST. H4K20 methylation states were detected using antibodies specific to H4K20me1 (1:1000; ab9051; Abcam), H4K20me2 (1:1000; ab9052; Abcam), and H4K20me3 (1:1000; ab9053; Abcam). Cell line validation was performed with anti-Halo (Promega, G921A) or anti GFP (Santa Cruz, sc-9996) antibodies. The following day, membranes were washed three times with 1× TBST and incubated with anti-mouse or anti-rabbit HRP-congugated secondary antibodies (1:500, GE Healthcare) and developed using ProSignal Pico (Prometheus).

### 3-D Protein structures

The three-dimensional structures were predicted using AlphaFold2 via the ColabFold platform. The amino acid sequences of Suv420H2^FL201^ (462 amino acids; Ensembl transcript ENST00000255613.8) and the Suv420H2^SV212^ (347 amino acids; Ensembl transcript ENST00000630497.1) were independently submitted for structure prediction. The predicted structures were visualized and analyzed using UCSF ChimeraX. Structures were displayed in cartoon representation and colored according to per-residue predicted local distance difference test (pLDDT) scores to assess prediction confidence. The predicted structures were then superimposed in ChimeraX to compare their structural organization, with particular focus on the SET domain. Structural images were generated in ChimeraX for figure preparation.

### Mitotic cell fractionation

Cell fractionation was conducted by plating approximately 1 × 10⁶ cells (Pfaff & King, 2013). The next day, cells expressing Suv420H2^FL201^-Halo or Suv420H2^SV212^-Halo were treated with 2 μg/ml doxycycline to induce protein expression. Six hours after doxycycline addition, cells were treated with 100 ng/ml nocodazole and incubated for approximately 18 hours. Mitotic cells were collected by shake-off and washed twice with ice-cold 1× PBS. Cells were centrifuged at 1,000 rpm for 5 minutes and resuspended in 100 μl of hypotonic buffer (10 mM HEPES (pH 7.9), 10 mM KCl, 0.1 mM EDTA, and 0.5 mM EGTA, supplemented with phosphatase inhibitor cocktail II (P5726; Sigma-Aldrich); & III (P0044; Sigma-Aldrich) at 1:1000 and protease inhibitor tablet (11836153001; Millipore Sigma)). Samples were incubated on ice for 15 minutes, then 6.16 μl of 10% NP-40 was added, and the samples were vortexed for 10 seconds. Samples were then incubated on a rotator at 4°C for 15 minutes and centrifuged at>10,000 rpm for 10 minutes at 4°C. Supernatant (soluble fraction) was transferred to a new microcentrifuge tube containing 4× sample buffer (0.25 M Tris-HCl, pH 6.8, 8% SDS, 30% glycerol, 0.02% Bromophenol Blue) and the remaining pellet (chromatin-bound fraction) was resuspended in 1× sample buffer. Subsequently, each sample was separated by SDS-PAGE gel. Protein distribution across the fractions was evaluated by Western blotting using a Halo tag (1:1000; G921A; Promega), histone H3 (1:20000; ab1791; Abcam) or GAPDH (1:50000; 60004-1-Ig; Proteintech) antibody.

### MNase assay

The MNase assay was performed as described in (Krishnan et al., 2022) with 2 × 10⁶ RPE-1 cells per sample. Cells were trypsinized and resuspended in 400 μl of ice-cold Buffer A. Buffer A (10 mM Hepes-KOH (pH 7.5), 10 mM KCl, and 1.5 mM MgCl2, 0.5 mM dithiothreitol, and a protease inhibitor cocktail (11836153001; Millipore Sigma)). Cells were incubated on ice for 10 minutes to allow swelling. Next, 400 μl of ice-cold Buffer A containing 0.4% NP-40 was added and incubate on ice for an additional 10 minutes. Cells were then centrifuged at 300 g for 5 minutes at 4°C to pellet nuclei and other cellular fragments. The isolated nuclei were washed with 1 ml PBS without disturbing the pellet and centrifuged at 2,800 g for 5 minutes at 4°C. The pellet was resuspended in 300 μl of 1× Micrococcal Nuclease Buffer supplemented with 100 μg/ml BSA. Micrococcal Nuclease was added at 1,500 units (M0247S; New England BioLabs), and samples were incubated at 37°C on a shaker at 300 rpm for various time intervals. At each time interval (2,3,6 and 30 mins), 45 μl of the reaction was removed along with an untreated control, and digestion was stopped by adding 5 μl of 0.5 M EGTA and 200 ng RNase A. Reactions were incubated at 37°C for 1 hour, then supplemented with 1% SDS and 10 μg proteinase K (3115879001; Millipore Sigma) and incubated at 55°C for overnight. To extract DNA, an equal volume of phenol/chloroform/isoamyl alcohol (25:24:1, P2069; Sigma-Aldrich) was added and vortexed vigorously. Samples were centrifuged at 16,000 g for 5 minutes, and the upper aqueous layer was transferred to a new tube. To precipitate the DNA, 20 μg GlycoBlue (AM9515; Thermofischer Scientific), 75 μl of 3 M NaOAc, and 750 μl of 100% ethanol was added to the aqueous phase. Precipitated DNA was washed twice with 70% ethanol and resuspended in H2O. DNA concentration was determined using NanoDrop, and 1 μg of DNA per lane was loaded onto a 0.8% agarose gel.

### RNA sequencing

Approximately 1 × 10^5^ cells were collected by centrifugation for each of three biological replicates of cells overexpressing Suv420H2^FL210^-GFP, overexpressing Suv420H2^SV212^-GFP, or parental hTERT-RPE1 cells. Cells were then resuspended in 50 μL DNA/RNA Shield™ (catalog no. R1100-50, Zymo Research), and submitted for Plasmidsaurus RNA-Seq (3′ end counting, Illumina NovaSeq X Plus). Gene-level quantification and differential gene expression analysis were performed using the Plasmidsaurus RNA-Seq analysis pipeline, using the human Ensembl genome as reference. In brief, Reads were quality filtered using fastp v0.24.0 with poly-X tail trimming, 3’ quality-based tail trimming, a minimum Phred quality score of 15, and a minimum length requirement of 25 bp. Quality of the filtered reads was assessed using FastQC v0.12.1. Filtered reads were aligned to the reference genome using STAR aligner v2.7.11b with non-canonical splice junction removal and output of unmapped reads, followed by coordinate sorting using samtools v1.21.

The unmapped reads were screened against a curated Mycoplasma reference panel using minimap2 v2.30 in short-read mode (-ax sr). Alignments were retained at mapping quality ≥20, sequence identity ≥90%, normalized alignment score ≥0.9, clipped-read fraction ≤0.5, and sequence entropy ≥1.5, then UMI-deduplicated using UMIcollapse v1.1.0 and summarized by species. Sample-level calls were generated using an internal classification procedure. An order-level positive screen required at least 2 samples from the order, processed on the same sequencing library, to test positive.

PCR duplicates were removed using UMI-based deduplication with UMIcollapse v1.1.0 using the directional clustering algorithm. Alignment quality metrics, strand specificity, and read distribution across genomic features were assessed using RustQC v0.2.1, with results aggregated into a comprehensive quality control report using MultiQC v1.33. Gene-level expression quantification was performed using featureCounts (subread package v2.1.1) with strand-specific counting, exon and three prime UTR as the feature identifiers grouped by gene_id, a minimum read overlap fraction of 10%, a minimum mapping quality of 1, and fractional assignment of multi-mapping and multi-overlapping reads. Final gene counts were annotated with gene name, gene biotype, and other metadata extracted from the reference GTF file. Sample-sample correlations for the sample-sample heatmap were calculated using Pearson correlation on log2-transformed CPM-normalized counts of the 1,000 most variable genes, with samples ordered by hierarchical clustering. PCA was performed on z-score standardized log2(CPM) values of genes passing expression-level filtering. Differential expression was performed with edgepython (QLF workflow: filter_by_expr, calc_norm_factors, estimate_disp, glm_ql_fit, glm_ql_ftest). Functional enrichment, when available, is performed using gene set enrichment analysis with gseapy v0.12.

## Acknowledgements

This work was supported by the National Science Foundation (2143869) award to AL Manning, Dr Helen G Vassallo Distinguished Presidential Professor.

## Author Contributions

M.H, N.M.H. and A.L.M. conceived and designed the study. M.H and N.M.H. performed the experiments and analyzed the data and A.L.M. supervised the project. A.L.M and M.H wrote the manuscript. All authors reviewed and approved the final manuscript.

## Data availability

The raw RNA sequencing data generated and analyzed during this study are publicly available in the NCBI GEO repository under accession GSE359652. https://www.ncbi.nlm.nih.gov/geo/query/acc.cgi?acc=GSE359652

