## Supplemental Materials for "A Suv420H2 Splice Variant regulates gene expression independent of methyltransferase activity"

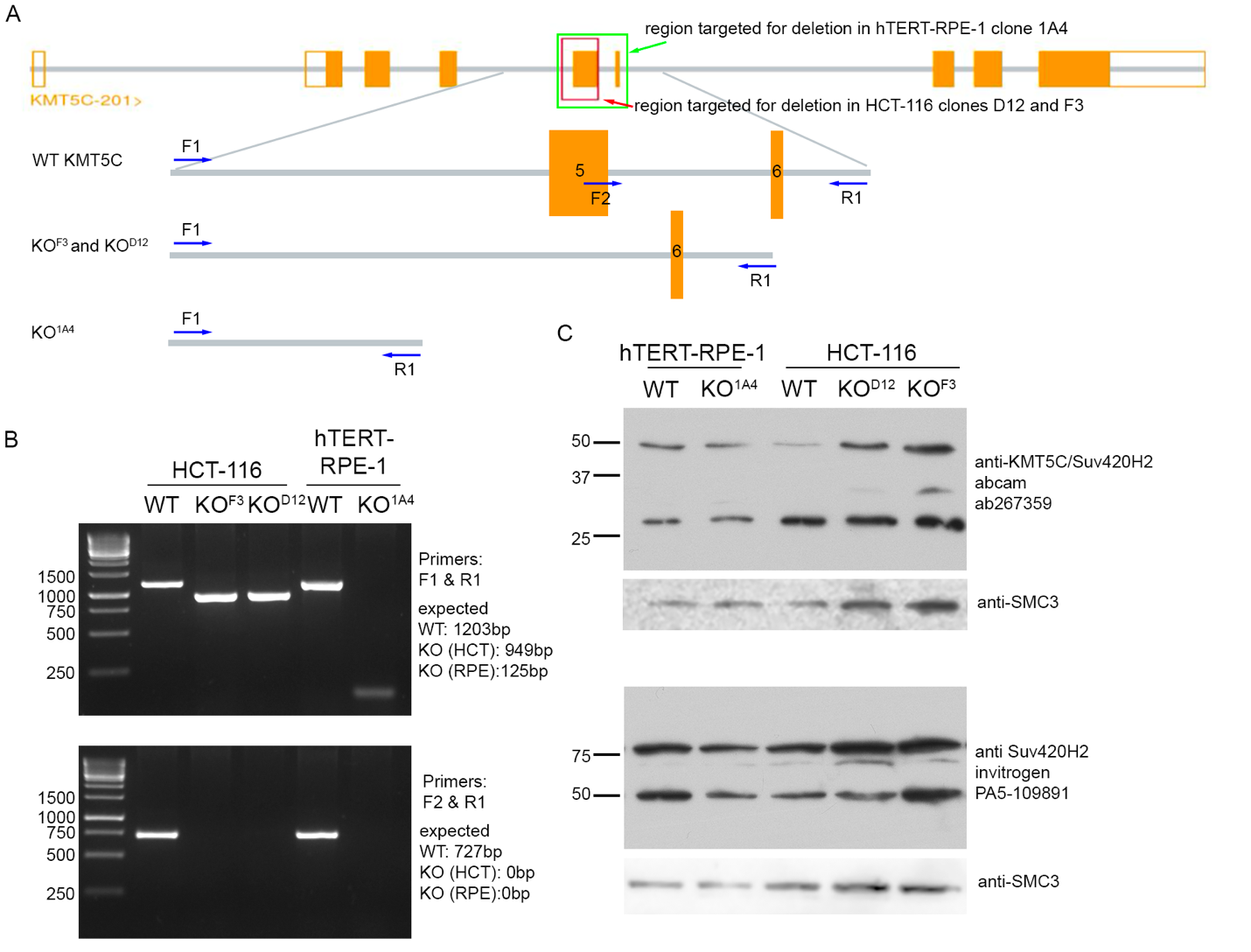
**Supplemental Figure 1: Nonspecific bands preclude antibody-based analysis of endogenous Suv420H2**. A) Three CRISPR-engineered Suv420H2 KO cell lines were developed and verified by PCR genotyping (B) and Sanger sequencing (not shown). Two commercially available KMT5C/Suv420H2 antibodies were tested and, although both detect multiple bands, including an ~50kDa band (the expected molecular weight of Suv420H2), neither show a shift or loss of band detection in cell lines with verified deletion, suggesting the ~50kDa band detected by each antibody is non-specific/not Suv420H2.

**Supplemental Table 1: Sequences of primers used in this study**

| **Gene** | **Forward** | **Reverse** |
| --- | --- | --- |
| **Primers for qPCR Validation** | | |
| GAPDH | CGGAGTCAACGGATTTGGTC | CTTCCCGTTCTCAGCCTTGA |
| PAGE5 | CGAGACTCAGCCGTGAGAGA | TGCTGGACAATCACAGGTCC |
| FBLN5 | CAGAGGAGGCCGACGTG | AGAATGGTAACAGTGAGTATCCTTT |
| LINC01320 | AGGTTGGAAACTGGACTGGG | ACCTTTGGGGACTGTGGAGA |
| LINC01234 | TCTGCCCTGACATCTCACCT | GAGTCCTGGGTGTTCTCCA |
| STXBP6 | GAGGAGCCTCGTGCTCTG | CACGCAGTGAATCGTGCAG |
| LINC00899 | GAGAGCCCCAGAACTTCCAA | TCTTGGGGCTGAGACCTCTT |
| TGM2 | GTCGCACTTGGAGGGTCTC | CTCTAAGACCAGCTCCTCGG |
| Znf32 | CCAGAATGTAGCGTTCTTCAATGT | TCCTGTAGCCTCAGAGTGGT |
| RBPMS2 | CCTGGAGGAGGAGGTCCG | AACAGGCTGTCTTGCAGTGA |
| LINC00665 | TCAGCACCCCTAGTGTCAGT | GAAAGGTGGATGGAGGGCAG |
| **Primers for Genotyping** | | |
| g-KMT5C F1 | GCGAGGCTCACACTGACAGG |  |
| g-KMT5C F2 | CAAACAGCCGGGCAACGCTG |  |
| g-KMT5C R1 | GTACTCAACCCGCAAGCGGAG |  |
| **Primers for RT PCR** | | |
| RT-KMT5C F1 | ACCTCGGTTTCCGCA |  |
| RT-KMT5C_R1 | ACGAGTGGACACGATCT |  |
| RT-KMT5C_R2 | GCCGTAGAAGCATGTCACCT |  |
